# time-ordVAE: improved temporal ordering of cells from single-cell gene expression time course data

**DOI:** 10.64898/2026.12.08.772290

**Authors:** William Morgans, Magnus Rattray

## Abstract

**Motivation:** Temporal labels provide valuable supervision for cellular time inference from single-cell RNA-sequencing time courses. These labels are assigned at the sample rather than individual-cell level and may be noisy, coarse or overlapping. Existing supervised approaches either treat sampling times as categorical classes or as precise continuous targets, despite sampling labels being ordered but imperfect proxies for individual-cell biological time.

**Results:** We present time-ordVAE, which combines ordinal temporal supervision with variational representation learning to bridge these classification and regression formulations and infer continuous cellular time. Across three large-scale datasets, time-ordVAE improves temporal inference across diverse data-splitting and temporal-labelling schemes. The method resolves temporal order within coarse and overlapping training labels and improves temporal-label classification under noisy supervision. In Drosophila, concordance with independently staged, higher-resolution bulk RNA-seq demonstrates cellular staging beyond the resolution of the training labels. These results support ordinal supervision as a principled framework for recovering continuous cellular time from imperfect sample-level temporal information.

**Availability:** Python package and code to reproduce results are available at https://github.com/ManchesterBioinference/time_ordVAE.

## 1 Introduction

Single-cell RNA sequencing (scRNA-seq) enables the measurement of gene expression at single-cell resolution, an important measure and determinant of cell state [1]. Many biological systems vary over time during biological processes such as development (embryogenesis and organogenesis) [2], disease progression [3], therapeutic response and cellular differentiation or reprogramming. Increasingly, scRNA-seq experiments are carried out at multiple time points across a dynamic biological process resulting in single-cell gene expression time course data [2, 4, 5, 6].

Due to difficulties in staging and natural variation in intrinsic cellular time, a single experiment can often capture cells from a range of times [7]. A key distinction is between wall-clock time, represented by the experimental sampling time, and biological time, represented by a cell’s position along a biological trajectory (pseudotime) [8]. Computational methods to infer pseudotime are often unsupervised and infer pseudotime by fitting curves in a latent representation, *e.g*. Monocle [9], or by identifying transitions between clusters, *e.g*. PAGA [10]. When applied to time-course data, cells are typically concatenated across sample times prior to trajectory inference [11]. This discards experimentally observed sampling times that could help improve the inferred ordering.

Several approaches have therefore incorporated temporal information into the analysis of single-cell time-course data. Optimal-transport [4, 12], diffusion-based [13] and stochastic dynamical models can generate cells at observed or intermediate time points. These methods model population-level transitions and do not necessarily assign a continuous temporal coordinate to each observed cell.

An alternative approach is to formulate cellular-time inference as a supervised-learning problem. Sampling-time labels are then used to learn a mapping from gene expression to cellular time, effectively smoothing the wall-clock time to produce finer-grained cell-level predictions.

GrandPrix implements a Gaussian process latent variable model in which sampling time is included as a prior on a latent variable, providing weak supervision [14], however GrandPrix does not scale to large datasets. Fully supervised methods include the neural-network regression model developed by Calderon et al., psupertime, Sceptic and TemporalVAE. Calderon et al. use a multilayer perceptron (MLP) trained with a mean squared error (MSE) loss to predict a time from gene expression [2]. Psupertime uses penalised ordinal regression to infer pseudotime from gene expression and identify time-varying genes [15]. Sceptic improved supervised pseudotime prediction by formulating inference as a non-linear classification problem. It uses support vector machines (or XGBoost for large datasets) to perform one-vs-rest classification, obtaining a pseudotime prediction as the probability-weighted average of the sampling-time classes [16]. TemporalVAE [17], combine temporal inference with representation learning by jointly training a variational autoencoder (VAE) to reconstruct gene expression and an MLP head which predicts cellular time from the inferred latent variables [17]. The MSE time-regression objective treats numerical sampling times as precise cell-level regression targets, although cells collected at the same time may occupy a range of positions along the underlying biological trajectory.

Ordinal regression provides an alternative formulation in which ordered sample times correspond to ordered categories [18]. This better reflects the structure of single-cell time-course data where sampling time constrains the plausible biological time without precisely determining its values. Here, we introduce time-ordVAE, which combines ordinal temporal supervision with variational representation learning to infer continuous cellular time. The non-linear encoder-decoder structure captures complex variation in high-dimensional gene-expression data, while the linear time prediction induces the latents to change smoothly with respect to time. We extend the ordinal regression framework to accommodate overlapping collection windows and our implementation scales to datasets containing millions of cells.

We benchmark time-ordVAE against published supervised time inference models across three atlas scale scRNA-seq time courses measuring performance in a range of training regimens. Additionally, we modulate training labels from dense to artificially coarsened and overlapping temporal-label schemes. The coarsened and overlapping schemes test whether methods can recover temporal structure below the resolution of their training labels rather than simply reproduce the observed sampling times. We verify this in Drosophila development with an independent, accurately staged bulk RNA-seq experiment. We demonstrate the efficacy of ordinal supervision, in terms of improved predictive performance and conceptually as a bridge between classification and regression approaches. The python code for time-ordVAE and code to reproduce the analysis in the paper can be found on Zenodo (https://zenodo.org/records/24168517) and GitHub (https://github.com/ManchesterBioinference/time_ordVAE).

## 2 Methods

### 2.1 VAE models for time series

Time-ordVAE is a VAE model with a linear time regression head to predict time from the latents (Figure 1d). VAE models have an encoder-decoder architecture (Figure 1d) and are a popular approach for learning latent representations (**z**) of single-cell data (**x**) [19]. VAE models maximise the ELBO which gives a lower bound on the log-likelihood of the data

**Figure 1:**
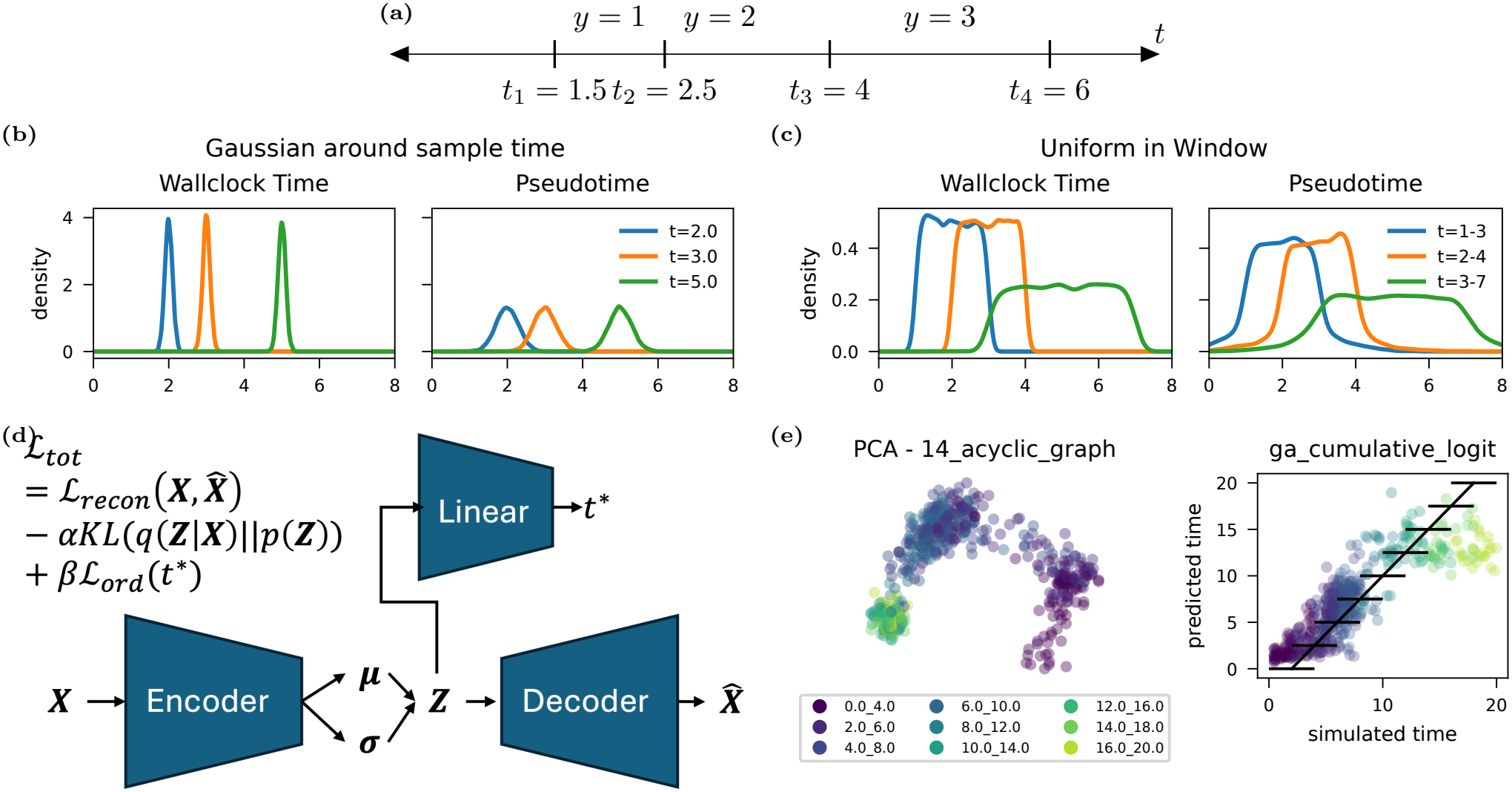
time-ordVAE for predicting pseudotime from scRNA-seq time series experiments. (a) Example of ordinal labels for a scRNA-seq time series where *y* gives the ordinal level and *t*_*i*_ gives the edges (in time) of the ordinal labels. This is an example of classes (*y*) and edges (*t*_*n*_) matches the example scheme in (b). (b), (c) Illustrations of wall-clock-time and pseudotime distributions for cells in multi-time-point scRNA-seq experiments. (b) Example in which cells from each sampling time are concentrated within a narrow range of wall-clock times, resulting in relatively narrow pseudotime distributions. (c) Example in which cells from each sampling time span a broader window of wall-clock times, resulting in broader, more overlapping pseudotime distributions. (d) Diagram of ord-timeVAE and key components of the loss function. (e) Example of an ordinal VAE model applied to synthetic data (generated by dyngen). Left shows PCA with cells grouped by time window. Right shows the predicted time vs simulated time, the black line indicates the diagonal and the windows used during training.

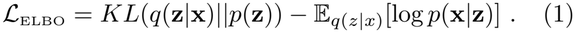

E_*q*(*z*|*x*)_[log *p*(**x**|**z**)] can be thought of as a reconstruction term and rewards the model for accurately predicting the data from the latents. When *p*(**x**|**z**) is normally distributed, this term is proportional to the L2 reconstruction (Figure 1d). We consider VAE models with both Gaussian and negative binomial likelihoods for the reconstruction loss. For models with a Gaussian likelihood, the gene counts are first log transformed. The KL term, *KL*(*q*(**z**|**x**)||*p*(**z**)), regularises the approximate posterior *q*(**z**|**x**) by penalising its divergence from the prior *p*(**z**), here *N* (**0, I**).

When applying VAEs to temporal datasets it is desirable that the learnt latent variables capture temporal variation. The relationship between pseudotime/developmental time and wall-clock/sample time is not exact and will vary depending on the biological context and experimental setup. For example, *in vitro* and/or precisely staged/sampled experiments will typically have tightly defined wall-clock times distributed around the sample time with some additional variation in pseudotime (Figure 1b). On the other hand imprecisely staged experiments such as the Drosophila embryos from Calderon *et al* [2] will capture groups of cells with a broad range of wall-clock times (Figure 1c), in this specific example embryos were collected from within overlapping windows. Generally, we expect that the distribution of pseudotimes is a noisy version of the wall-clock time distribution. To predict the pseudotimes, we use a linear network which predicts a latent time *t*^*^ from the VAE’s latents **z**

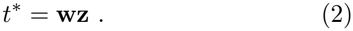

We consider three regression losses (two of which are ordinal) to capture the deviation of this inferred time *t*^*^ from the wall-clock time label: MSE, cumulative logit (alias proportional odds) [18] and the ordered probit model [20]. Ordinal regression models are regression models where the target variable is ordinal *i.e*. ordered categorical data. They predict a continuous latent variable, *i.e. t*^*^, and map it to the ordered classes by learning class thresholds (Figure 1a). See supplementary sections 1.1.2 and 1.1.1 for more details. In our application we fix the class thresholds to the known time windows (or midpoints between sample times) and can therefore interpret *t*^*^ as an inferred latent time. We adapt the method to work in the case of overlapping time windows (Supplementary Figure 1a) by creating a set of non-overlapping windows and mapping those back to the original ones (Supplementary Figure 1b). When *t*^*^ is in an overlapping region an equal weight is given to each of the original ordinal classes.

We illustrate time-ordVAE by applying a VAE with a Gaussian reconstruction likelihood loss and a cumulative logit time regression model to published synthetic data generated by dyngen [21]. We apply k-fold cross-validation and present the predictions on held-out folds. The dataset has an acyclic graph structure where the terminal state is reached prior to the final simulation time. The model accurately predicts time while the cells are in transitory states (whole dataset Spearman correlation= 0.85), however the prediction is worse once the cells reach the terminal state and pseudotime and simulation time are decoupled.

### 2.2 Benchmarking

We benchmarked time-ordVAE on three large scale scRNA-seq time series with a variety of temporal resolutions and label schemes. Information on each dataset can be found in supplementary section 1.3. We benchmark against previously published supervised time-prediction methods (sceptic, psupertime, temporalVAE and RaPTOR). We assess the methods ability to accurately predict time in terms of classification accuracy, correlation (Pearson, Spearman and Kendall) and distance (MSE). Furthermore, we coarsen sample times for use during training while evaluating using the original sample times. This allows us to assess whether methods can predict time at a higher resolution than the sample labels. See supplementary section 1.2 for details on specific methods.

### 2.3 scRNA-seq data processing

The scRNA-seq datasets were processed using scanpy [22] (version 1.10.4). The following quality control metrics were computed: total_counts, n_genes_by_counts, % counts in top 20 genes and mitochondrial fraction. We filtered outlier cells based on median absolute deviation within the batches of each dataset. We used a threshold of 3 for the mitochondrial fraction and 5 for the other metrics. Additionally, we removed cells with a mitochondrial fraction above 8%. For methods which use highly variable genes we used the scanpy implementation of highly variable gene selection. The set of highly variable genes was calculated for each model fit using only the training data. The top 2000 genes were selected.

## 3 Results

### 3.1 Benchmarking using Waddington-OT dataset

We applied six VAE models with linear time prediction heads, and three published models (Sceptic, temporalVAE and psupertime) to the Waddington-OT dataset. The six VAE models include all combinations of two reconstruction losses (Gaussian (ga) and negative binomial (nb)) with three regression losses (MSE, cumulative logit (cl) and ordered probit (ord)). The Waddington-OT dataset is a densely sampled scRNA-seq dataset (252,656 cells, 27,998 genes, 40 time points) measuring an 18-day time course of mouse embryonic fibroblasts being reprogrammed to induced pluripotent stem cells [4]. We took advantage of the dense sampling to train models using different time-label schemes: base (the highest resolution labels), coarsened (comprising two adjacent time-points) and overlapping (comprising two adjacent time-points with neighbouring labels sharing one time-point). We then evaluated performance on higher resolution ground truth data *i.e*. base (Figure 2a). We considered three datasplits: (1) all-train, in which models were trained on the full dataset (analogous to the traditional pseudotime task of inferring temporal order across all cells); (2) in-distribution, testing using k-fold cross-validation; and (3) out-of-distribution testing (leave-one-out), in which each time point was held out in turn and predicted by a model trained on the remaining time points. In the test-out-distribution scheme with overlapping window labels there will be cells with the same ground truth time label in the test set and the train set. Time prediction was evaluated in terms of correlation (Pearson, Spearman and Kendall), classification accuracy and distance (MSE). Results are not shown for psupertime on the test-out-distribution base and overlapping experiment due to excessive run time (*>* 10 days).

**Figure 2:**
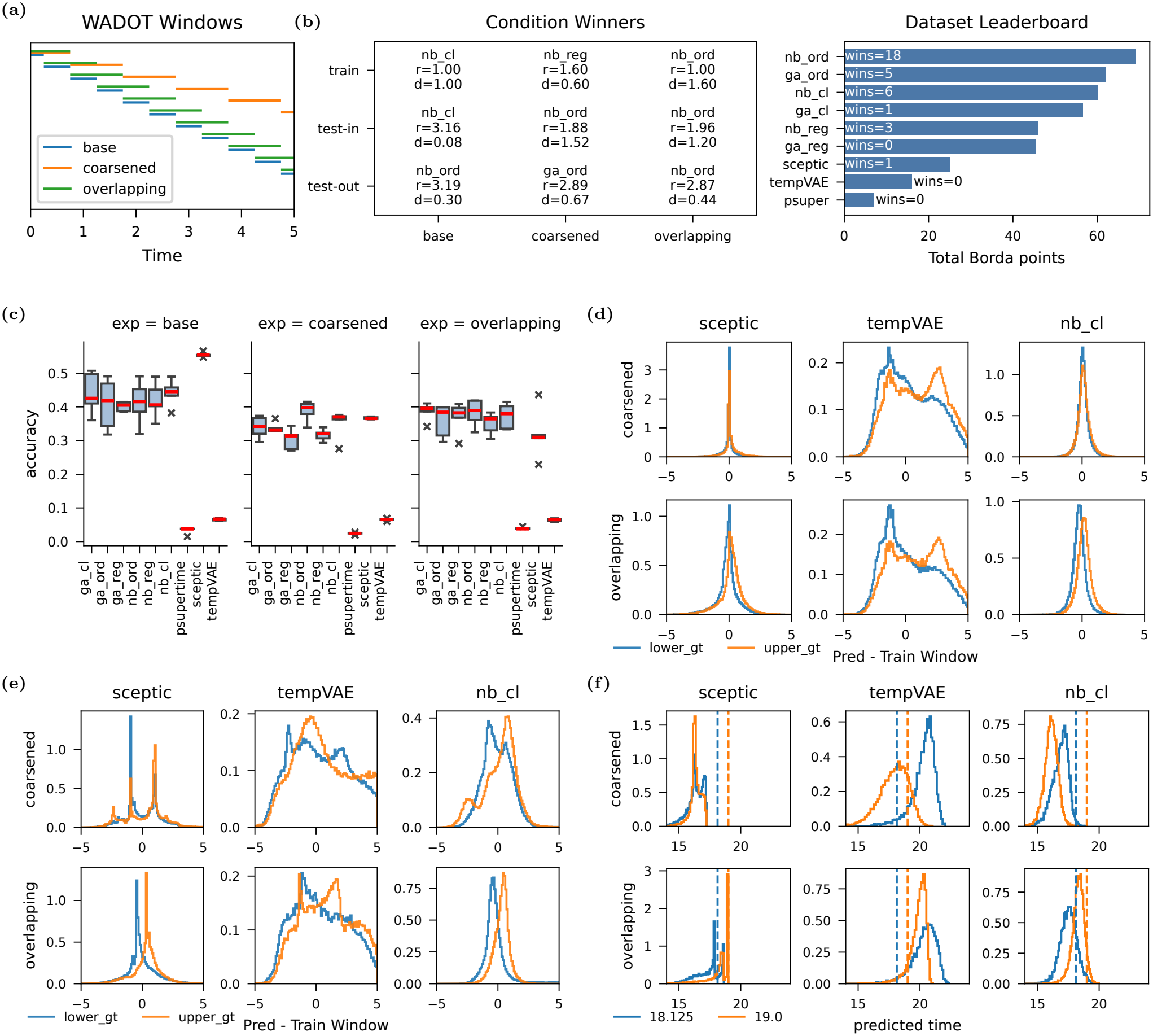
Benchmarking carried out on Waddington-OT dataset. (a) Overview of time windows used in the Waddington-OT dataset. Base is the highest resolution (*i.e*. collection time). (b) Summary of best-performing method per task based on average rank across metrics (left), r indicates average rank and d indicates distance to next best method. (right) Bar chart of Borda points, *i.e*. N - rank + 1, of average rank across metrics for each task. Methods were evaluated against the ground truth time based on correlation (Pearson, Kendall and Spearman), distance (MSE) and class accuracy. (c) Boxplots of prediction accuracy on test cells using k-fold training scheme for different resolution training windows. (d) and (e) Histograms showing the distribution of predicted times for cells with the same training label but different ground truth labels, for the k-fold and leave-one-out training schemes, respectively. (f) Distribution of predicted times for the final window of models trained using the leave-one-out prediction scheme. Time predictions are grouped by ground truth time points. The dotted line indicates the sample time.

Across the different combinations of label resolution and training splits the nb-ord model is the best-performing model on 5 of the 9 tasks as measured by average rank across all metrics (Figure 2b). Additionally, when comparing Borda points (*i.e*. N - rank + 1) nb-ord is the top-performing model. Overall, the linear-time VAE models perform strongly across evaluation settings, with ordinal-loss models achieving the highest aggregate performance across the different label schemes. Amongst the linear-time VAE models, those with negative binomial reconstruction likelihoods outperform those with Gaussian reconstruction likelihoods. The best-performing regression losses are the ordered probit followed by cumulative logit and then MSE regression, supporting the use of ordinal rather than point-valued temporal supervision when sampling times provide imperfect cell-level temporal labels.

Sceptic ranks higher on accuracy than on correlation metrics or MSE (Supplementary Figure 2b). This is unsurprising: Sceptic is an ensemble classifier optimised for accuracy. In the all-train and test-in-distribution training regimens, Sceptic’s accuracy rank worsens when coarsened and overlapping training labels are used (Figure 2c and Supplementary Figure 2b). Figure 2c shows the accuracy across folds from the test-in-distribution experiment. As expected there is a drop-off across most methods between the base and coarsened train labels. However, the VAE models with linear time prediction improve in the overlapping windows training regimen. This suggests Sceptic performs best as a classification tool but less well at inferring higher-resolution time than the given labels, whereas VAEs with linear prediction heads perform better at fine-grained time inference.

To determine whether methods recover temporal structure at a higher resolution than the training labels, we took windows from the coarsened and overlapping experiments, grouped cells by their ground truth time label and plotted histograms of the predicted time for the test-in-distribution (Figure 2d) and test-out-distribution (Figure 2e) test-train splits. temporalVAE produces broader distributions reflecting its lower accuracy, although in both applications the distribution of the later ground truth time (orange) is shifted later than the earlier ground truth time (blue). Both Sceptic and nb-cl have no separation in the coarsened case and a slight separation in the overlapping case for the test-in-dist experiment. The difference is greater in the test-out-distribution setting, although this may be driven in part by ground truth labels contained within the test window being present in the train data (a property of the overlapping-windows setup). Interestingly, in the coarsened experiment both Sceptic and nb-cl better separate the earlier and later ground truth labels in the test-out-dist setting (Figure 2e) relative to the test-in-dist setting (Figure 2d). Additionally, Sceptic produces a distribution of times heavily weighted at time labels in the data (as its time inference is given by Σ_*t ∈ T*_ *t*\**p*(*t*)) whereas the times predicted by nb-cl and the other VAE models with linear time prediction heads vary more smoothly. This behaviour is consistent with the continuous cellular-time formulation underlying time-ordVAE and may be advantageous in densely sampled biological systems where pseudotime distributions from adjacent sampling times are expected to overlap.

Finally, we determined each method’s ability to perform extrapolation by viewing the predicted times for the last two ground truth time points in the test-out-distribution task. For the coarsened label scheme both ground truth times are in the last training window and so are out-of-distribution. For the overlapping case the 18.125 time point is in two training windows and so is in-distribution, whereas no cells in the final time point (19) are used during training. In the coarsened case, the models perform poorly. A common failure mode is that they predict the maximum time observed during training and fail to correctly order the ground-truth times. Sceptic and nb-cl perform better in the overlapping case and correctly order the last two ground truth times, even though the final time point is not seen during model training.

### 3.2 Benchmarking using a larger mouse embryonic dataset

Next we applied a subset of the methods to a larger dataset (11,200,003 cells and 5,000 genes), spanning embryonic day 8 to birth (day 19.75) of mouse gestation (43 time-points). As for Waddington-OT, we took advantage of the large number of densely sampled time-points to create different training labels: base, coarsened and overlapping (Figure 3a). Due to the larger size of the dataset we applied a smaller subset of methods which would run on the dataset: our linear time VAE models, Sceptic and psupertime. Sceptic was run in xgboost mode (instead of SVM mode) to allow it to scale to the larger dataset. This is a less controlled system than Waddington-OT (*in vivo vs in vitro*) and therefore we expect the staging of the embryos to be less precise than in the Waddington-OT case.

**Figure 3:**
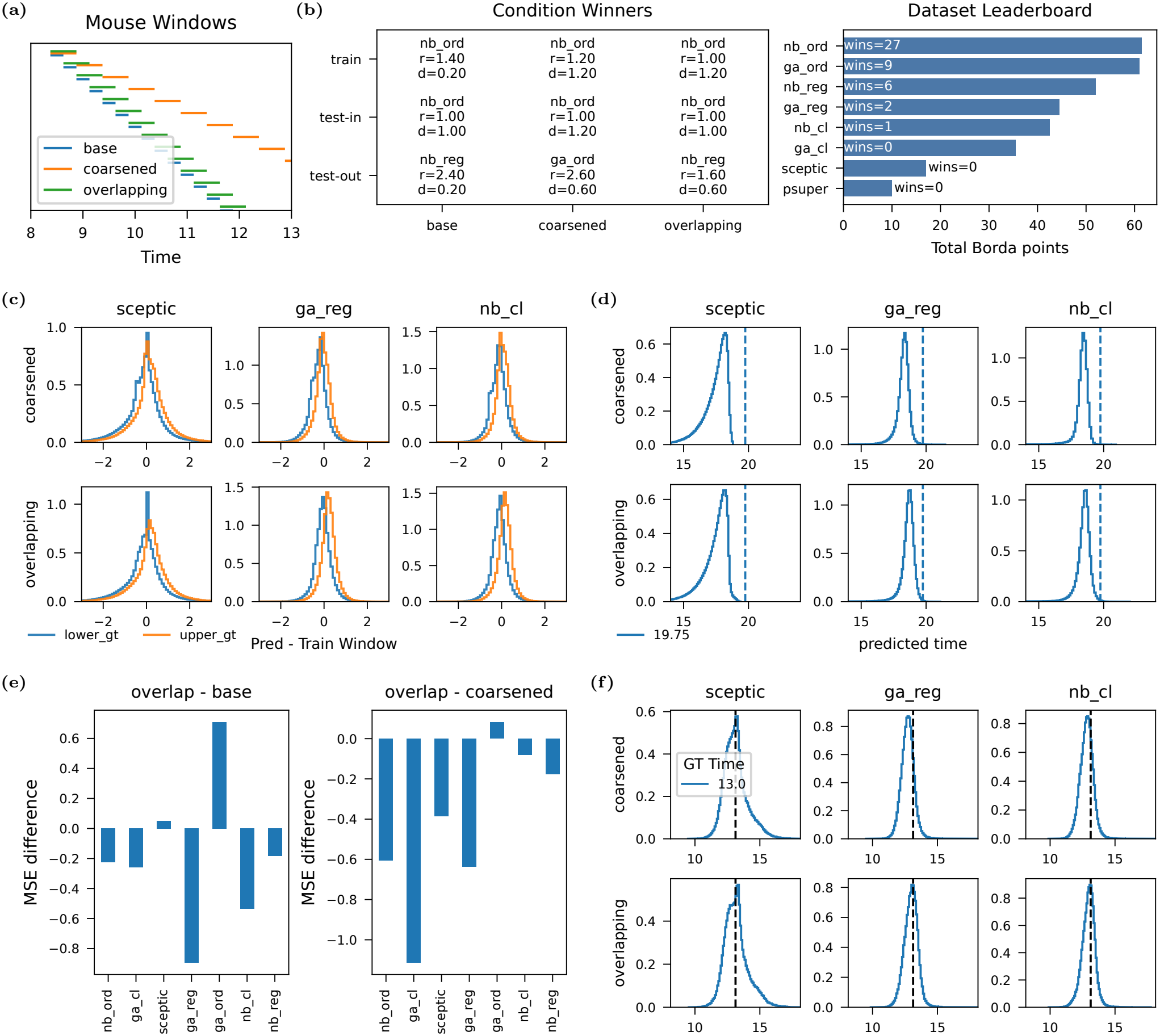
Benchmarking on the mouse embryogenesis dataset. (a) Overview of time windows used in the mouse dataset. Base is the highest resolution (*i.e*. collection time). (b) Summary of best-performing method per task based on average rank across metrics (left), r indicates average rank and d indicates distance to next best method. (right) Bar chart of Borda points *i.e*. N - rank + 1, of average rank across metrics for each task. Methods were evaluated against the ground truth time based on correlation (Pearson, Kendall and Spearman), distance (MSE) and class accuracy. The training labels used for time are given by (a). (c) Histograms showing the distribution of predicted times for cells with the same training label but different ground truth labels on training data for the coarsened and overlapping windows. (d) Distribution of predicted times for the final held-out time-point. (e) MSE difference of time predictions on final held-out time-point between different resolution training labels. (f) Distribution of time predictions on held-out time-point 13 hours. The black dotted line indicates the sample time.

Due to the size of the dataset, each model was trained once per evaluation on the dataset, leading to a less comprehensive evaluation of different training schemes. As before the models were evaluated on different data schemes: train, test-in-distribution and test-out-distribution. The test-out-distribution set comprised days 10, 13, 15, 17 and 19.75 (*i.e*. the postnatal time point), the test-in-distribution set contained 5% of the remaining times, and all other data-points were used to train the models.

The linear time VAE models outperform both Sceptic and psupertime across the different training and label schemes (Figure 3b). The nb-ord and ga-ord models are the two top-performing models on the training data and the test-in-distribution data (Supplementary Figures 3b and 3c). However, nb-ord performs worse on the held-out interpolation time-points (Supplementary Figure 3d). For the held-out time-points, psupertime and Sceptic outperform some of the VAE models (in terms of accuracy) and the best-performing model overall is ga-ord. To assess whether the models recovered temporal structure at a higher resolution than the training labels, we compared predicted times for cells with different ground-truth sample times assigned to the same training label. Sceptic and the linear-time VAE models were able to distinguish between cells with different ground-truth sample times but the same training label (Figure 3c). The separation in predicted time for cells with different sample times but the same training label was greater in the overlapping labels case than the coarsened labels case. As in the Waddington-OT dataset, none of the methods were able to accurately extrapolate to the final held-out time-point with the distribution of predicted times limited to the maximum time seen during training (Figure 3d). There is a slight improvement in the overlapping labels case relative to training with base labels or coarse labels, indicated by a smaller MSE (Figure 3e). Models perform better at interpolation, *i.e*. inferring held-out times within the range of the time course (Figure 3f). Sceptic, ga-reg and nb-cl all predict times centred around the sample time with ga-reg and nb-cl having a smoother distribution of predicted times and a higher density at the sample time.

### 3.3 Benchmarking on Drosophila embryogenesis

Finally, we applied supervised time prediction methods to a scRNA-seq dataset of Drosophila development (462,243 cells x 23,932 genes) comprising 11 time windows (Figure 4a). Given the smaller number of time points we did not perform any subsampling of the labels. The staging for this dataset was less precise than the previous two datasets. Each single scRNA-seq experiment was carried out on embryos collected from a time window after egg lay *e.g*. 1–3 hours. The time windows for each experiment overlap (*e.g*. Figure 1c). In addition to previously applied methods we also applied RAPToR [23], which can predict developmental time from gene expression using a pre-trained model.

**Figure 4:**
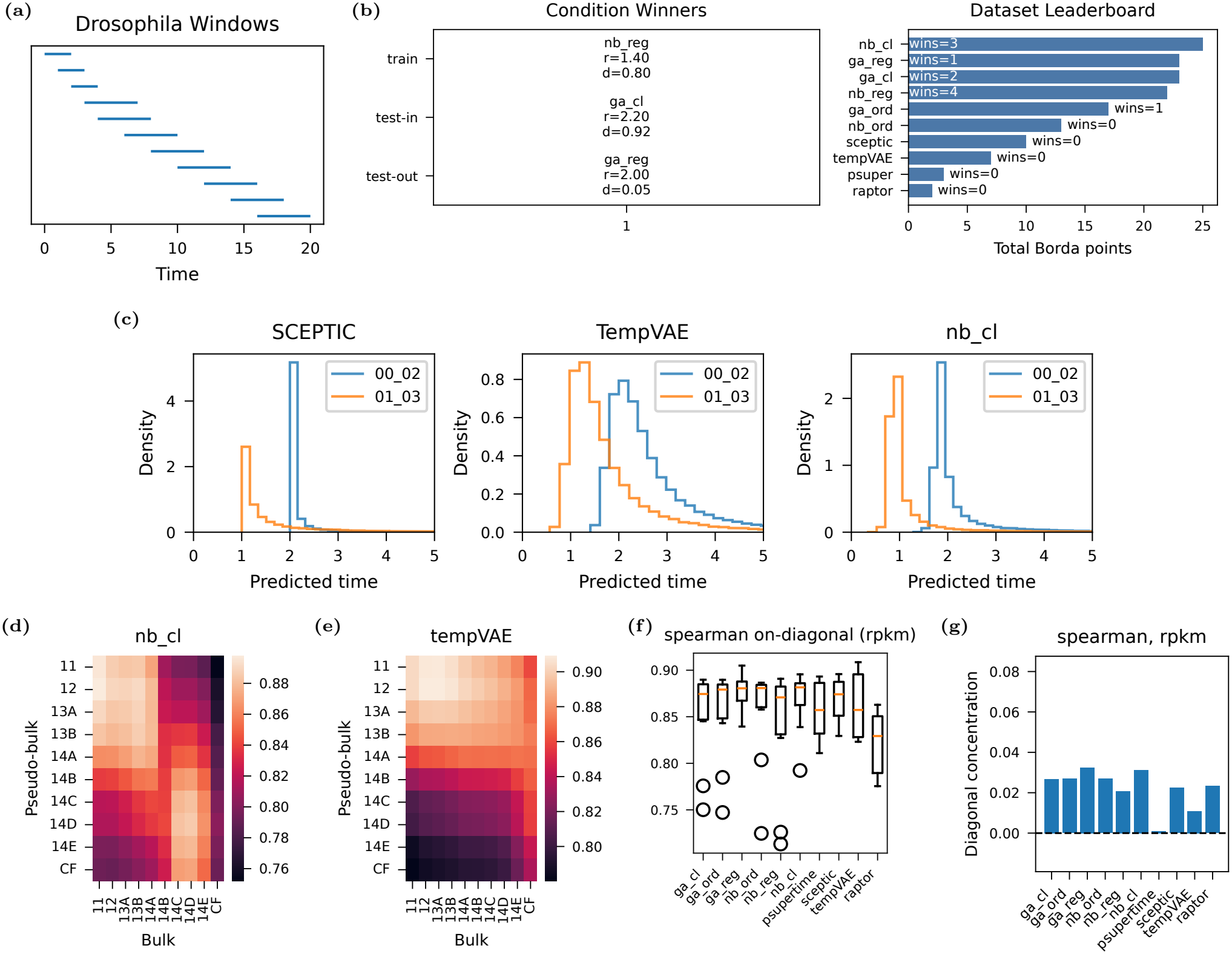
Benchmarking on the Drosophila embryogenesis dataset. (a) Overview of time windows used in the Drosophila dataset. (b) Summary of best-performing method per training split based on average rank across metrics (left), r indicates average rank and d indicates distance to next best method. (right) Bar chart of Borda points *i.e*. N - rank + 1, of average rank across metrics for each training split. Methods were evaluated against the ground truth time based on correlation (Pearson, Kendall and Spearman), distance (MSE) and class accuracy. (c) Histograms showing the distribution of predicted times for cells with the same training label but different ground truth labels on training data for the coarsened and overlapping windows. (d) and (e) Spearman correlation between pseudo-bulk (from scRNA-seq) and bulk RNA-seq for nb-cl and temporalVAE, respectively. (f) Boxplots of Spearman correlations on the diagonal (*i.e*. where the predicted time to matches the sample time) for each method. (g) Boxplots of the difference between the mean of the diagonal and off-diagonal Spearman correlations for each method.

Overall the best-performing model was nb-cl, followed closely by ga-reg, ga-cl and nb-reg (Figure 4b). nb-reg was the best-performing model on the training data (Supplementary Figure 4b). Whereas, ga-cl was the best-performing model on the test-in-distribution and test-out-distribution data splits (Supplementary Figures 4c and 4d). For the out-of-distribution data, Sceptic ranked higher on accuracy relative to correlation metrics and MSE, and temporalVAE ranked higher on correlation metrics (Supplementary Figure 4d). Additionally, the nb-reg and ga-reg methods typically rank higher on MSE and accuracy relative to correlation. As before, all methods struggled with extrapolation, *i.e*. making predictions in cells outside the range of the training data. Figure 4c shows models fail to correctly order cells from the first two time windows in the test-out-distribution analysis. The full pseudotime distribution plots for train, test-in-distribution and test-out-distribution are in Supplementary Figure 5.

Next we sought to identify whether models could stage cells at a higher temporal resolution than the labels used for training using an independent source of temporal information. To do this we compared the single-cell data with bulk RNA-seq sampled at 10-20 minute intervals (according to nuclear cycle nuclear cycles). We created pseudo-bulk from the single-cell by grouping cells using the time intervals in Table 1. We converted the pseudo-bulk and bulk RNA-seq to FPKM to facilitate comparison. The Spearman correlation between the pseudo-bulk and bulk data was calculated for all genes across all time-points (Figures 4d and 4e). Rank correlations are high across all times, likely because most genes show little variation over time. However, the largest correlations are seen on the diagonal indicating predicted time (in the scRNA-seq) matches the staged time (in the bulk RNA-seq) as this is where the gene expression profiles are most similar. For each bulk RNA-seq time point, correlation increases towards the matching pseudo-bulk time point. The nb-ord and nb-cl methods have the highest median correlations on the diagonal (Figure 4f). To quantify the specificity we compared the difference of the means of the diagonal and off-diagonal correlations (Figure 4g). Psupertime is the worst-performing model with almost no enrichment on the diagonal relative to the off-diagonal. ga-reg and nb-cl are the models with the largest on-diagonal enrichment with average Spearman correlations 0.03 higher.

**Table 1:** Nuclear-cycle stages used to define the bulk RNA-seq time windows, with start and end times in minutes after egg laying.

| **Stage** | **Start** | **End** |
|---|---|---|
| 11 | 95 | 105 |
| 12 | 105 | 115 |
| 13A | 115 | 125 |
| 13B | 125 | 145 |
| 14A | 145 | 160 |
| 14B | 160 | 175 |
| 14C | 175 | 190 |
| 14D | 190 | 205 |
| 14E | 205 | 220 |
| CF | 220 | 235 |

## 4 Discussion

Our results demonstrate the utility of combining the classification and regression characteristics of supervised cellular-time inference through ordinal regression. Classification-based approaches accommodate discrete sample-level labels but do not directly model temporal continuity, whereas regression-based approaches preserve continuity but treat sampling times as precise cell-level targets. The authors of Sceptic previously highlighted this trade-off [16], suggesting that the classification and regression characteristics of pseudotime inference could be combined within a single loss function. time-ordVAE provides one such formulation by treating temporal labels as ordered intervals while learning an underlying continuous cellular-time coordinate. Across dense, coarsened and overlapping temporal-label schemes, this formulation consistently supported accurate temporal inference and recovery of temporal structure at higher resolution than the training labels.

In the presented work we demonstrate the suitability of ordinal regression for pseudotime inference from densely sampled time series data, however this may not be the case across all datasets. In less densely sampled time series data the distribution of pseudotimes from adjacent time points may not overlap, such as the datasets used for benchmarking by Sceptic [16], in this case classification may be more appropriate. Establishing these regimes will require systematic comparisons across datasets with controlled variation in temporal spacing, label uncertainty and developmental synchrony.

Our results show that supervised learning methods can effectively infer time within the range of the training labels but struggle to extrapolate beyond the range of the training labels. To perform well in the extrapolation case model architectures which model the underlying dynamical system may be required for example, Alatkar *et al* [24]. These methods are typically focused on generative modelling and do not make predictions on observed cells or account for differences in wall-clock and pseudotime. In contrast, our method is focused on predicting pseudotime from observed cells and can be used to infer higher resolution time from coarsened labels.

We are aware of one other method which uses ordinal regression within a VAE (EXPORT), which has been applied to inferring drug perturbation levels [25]. The method uses a cumulative logit regression head with a non-linear time prediction head and a sparse, linear and pathway-constrained decoder (inspired by the VEGA architecture [26]). Conversely, our method uses a non-linear decoder and a linear time prediction head, making it relatively easy to determine how the time prediction varies with latents but harder to determine how gene expression varies with the latents. Future work could investigate the effect of different decoder architectures and regression heads on time inference, quality of the learnt latent space and interpretability of the learnt latent space, in terms of gene expression and pathway activity.

## 5 Conclusion

We have presented a new method for inferring pseudotime from scRNA-seq time series data. Our method addresses the disconnect between continuous developmental trajectories and ordered but imprecise sample-level temporal labels typically available in scRNA-seq time courses. We benchmarked our method against existing methods on three large-scale scRNA-seq time series datasets, demonstrating improved accuracy and correlation with ground truth time. Importantly, our method can infer time at a higher resolution than the labels used for training. These results support ordinal supervision as a principled framework for incorporating imperfect sample-level temporal information into continuous cellular-time inference. Our method is implemented in PyTorch. The code for the models and scripts to reproduce the analysis are available at https://github.com/ManchesterBioinference/time_ordVAE.

## Supporting information

Supplementary Sections

## 6 Declarations

### 6.1 Ethics approval and consent to participate

Not applicable.

### 6.2 Consent for publication

Not applicable.

### 6.3 Availability of data and materials

The time-ordVAE source code and code to reproduce the results in the manuscript are available at https://zenodo.org/records/24168517. The scRNA-seq datasets used for benchmarking are available online. The Drosophila and Waddington-OT datasets were downloaded from GEO (GSE190149 and GSE122662) and the mouse embryogenesis atlas was downloaded from https://omg.gs.washington.edu/. The synthetic data was downloaded from Zenodo (https://doi.org/10.5281/zenodo.1443566, doi: 10.5281/zenodo.1443566).

### 6.4 Competing interests

Not applicable.

### 6.5 Funding

This work was supported by the Wellcome Trust [227415/Z/23/Z].

### 6.6 Author contributions

W.M.: Conceptualisation, data curation, formal analysis, investigation, methodology, Software, validation, visualization, writing—original draft. M.R.: Conceptualisation, supervision, methodology, writing—review and editing, and funding acquisition. All authors read and approved the final manuscript.

## 6.7 Acknowledgements

The vs code extension “Github Copilot Chat” was used as a coding assistant during this work to edit code and aid debugging. Microsoft Copilot was used for iterative editing of the manuscript to improve the wording and readability of the text. In both uses cases, the GenAI tools were specifically prompted, and their outputs were critically reviewed.

## Notes

https://github.com/ManchesterBioinference/time_ordVAE

### Competing Interest Statement

The authors have declared no competing interest.

## References

[1] Jeongwoo Lee, Do Young Hyeon, and Daehee Hwang. Single-cell multiomics: technologies and data analysis methods. Experimental & Molecular Medicine, 52(9):1428–1442, September 2020. Number: 9.

[2] Diego Calderon, Ronnie Blecher-Gonen, Xingfan Huang, Stefano Secchia, James Kentro, Riza M. Daza, Beth Martin, Alessandro Dulja, Christoph Schaub, Cole Trapnell, Erica Larschan, Kate M. O’Connor-Giles, Eileen E. M. Furlong, and Jay Shendure. The continuum of Drosophila embryonic development at single-cell resolution. Science (New York, N.Y.), 377(6606):eabn5800, August 2022.

[3] Z. L. Liu, X. Y. Meng, R. J. Bao, M. Y. Shen, J. J. Sun, W. D. Chen, F. Liu, and Y. He. Single cell deciphering of progression trajectories of the tumor ecosystem in head and neck cancer. Nature Communications, 15(1):2595, March 2024.

[4] Geoffrey Schiebinger, Jian Shu, Marcin Tabaka, Brian Cleary, Vidya Subramanian, Aryeh Solomon, Joshua Gould, Siyan Liu, Stacie Lin, Peter Berube, Lia Lee, Jenny Chen, Justin Brumbaugh, Philippe Rigollet, Konrad Hochedlinger, Rudolf Jaenisch, Aviv Regev, and Eric S. Lander. Optimal-Transport Analysis of Single-Cell Gene Expression Identifies Developmental Trajectories in Reprogramming. Cell, 176(4):928–943.e22, February 2019.

[5] Darren A. Cusanovich, James P. Reddington, David A. Garfield, Riza M. Daza, Delasa Aghamirzaie, Raquel Marco-Ferreres, Hannah A. Pliner, Lena Christiansen, Xiaojie Qiu, Frank J. Steemers, Cole Trapnell, Jay Shendure, and Eileen E. M. Furlong. The cis-regulatory dynamics of embryonic development at single-cell resolution. Nature, 555(7697):538–542, March 2018.

[6] Jingjing Sun, Chen Zhang, Fan Gao, and Angelike Stathopoulos. Single-cell transcriptomics illuminates regulatory steps driving anterior-posterior patterning of Drosophila embryonic mesoderm. Cell Reports, 42(10):113289, October 2023.

[7] Cole Trapnell, Davide Cacchiarelli, Jonna Grimsby, Prapti Pokharel, Shuqiang Li, Michael Morse, Niall J. Lennon, Kenneth J. Livak, Tarjei S. Mikkelsen, and John L. Rinn. The dynamics and regulators of cell fate decisions are revealed by pseudotemporal ordering of single cells. Nature Biotechnology, 32(4):381–386, April 2014.

[8] Wouter Saelens, Robrecht Cannoodt, Helena Todorov, and Yvan Saeys. A comparison of single-cell trajectory inference methods. Nature Biotechnology, 37(5):547–554, May 2019.

[9] Koen Van den Berge, Hector Roux de Bézieux, Kelly Street, Wouter Saelens, Robrecht Cannoodt, Yvan Saeys, Sandrine Dudoit, and Lieven Clement. Trajectory-based differential expression analysis for single-cell sequencing data. Nature Communications, 11(1):1201, March 2020.

[10] F. Alexander Wolf, Fiona K. Hamey, Mireya Plass, Jordi Solana, Joakim S. Dahlin, Berthold Göttgens, Nikolaus Rajewsky, Lukas Simon, and Fabian J. Theis. PAGA: graph abstraction reconciles clustering with trajectory inference through a topology preserving map of single cells. Genome Biology, 20(1):59, March 2019.

[11] Jinming Cheng, Gordon K. Smyth, and Yunshun Chen. Unraveling the timeline of gene expression: A pseudotemporal trajectory analysis of single-cell RNA sequencing data. F1000Research, 12:684, November 2023.

[12] Dominik Klein, Giovanni Palla, Marius Lange, Michal Klein, Zoe Piran, Manuel Gander, Laetitia Meng-Papaxanthos, Michael Sterr, Lama Saber, Changying Jing, Aimée Bastidas-Ponce, Perla Cota, Marta Tarquis-Medina, Shrey Parikh, Ilan Gold, Heiko Lickert, Mostafa Bakhti, Mor Nitzan, Marco Cuturi, and Fabian J. Theis. Mapping cells through time and space with moscot. Nature, 638(8052):1065–1075, February 2025.

[13] Erpai Luo, Minsheng Hao, Lei Wei, and Xuegong Zhang. scDiffusion: conditional generation of high-quality single-cell data using diffusion model. Bioinformatics, 40(9):btae518, September 2024.

[14] Sumon Ahmed, Magnus Rattray, and Alexis Boukouvalas. GrandPrix: scaling up the Bayesian GPLVM for single-cell data. Bioinformatics, 35(1):47–54, January 2019.

[15] Will Macnair, Revant Gupta, and Manfred Claassen. psupertime: supervised pseudotime analysis for time-series single-cell RNA-seq data. Bioinformatics, 38(Supplement_1):i290–i298, June 2022.

[16] Gang Li, Hyeon-Jin Kim, Sriram Pendyala, Ran Zhang, Jean-Philippe Vert, Christine M. Disteche, Xinxian Deng, Douglas M. Fowler, and William Stafford Noble. Sceptic: pseudotime analysis for time-series single-cell sequencing and imaging data. Genome Biology, 26:209, July 2025.

[17] Yijun Liu, Fangxin Cai, Melania Barile, Yi Chang, Dandan Cao, and Yuanhua Huang. Temporal-VAE: atlas-assisted temporal mapping of time-series single-cell transcriptomes during embryo-genesis. Nature Cell Biology, 27(11):1982–1992, November 2025.

[18] Peter McCullagh. Regression Models for Ordinal Data. Journal of the Royal Statistical Society: Series B (Methodological), 42(2):109–127, January 1980.

[19] Romain Lopez, Jeffrey Regier, Michael B. Cole, Michael I. Jordan, and Nir Yosef. Deep generative modeling for single-cell transcriptomics. Nature Methods, 15(12):1053–1058, December 2018.

[20] Richard D. McKelvey and William Zavoina. A statistical model for the analysis of ordinal level dependent variables. The Journal of Mathematical Sociology, 4(1):103–120, January 1975. eprint: 10.1080/0022250X.1975.9989847.

[21] Robrecht Cannoodt, Wouter Saelens, Louise Deconinck, and Yvan Saeys. Spearheading future omics analyses using dyngen, a multi-modal simulator of single cells. Nature Communications, 12(1):3942, June 2021.

[22] F. Alexander Wolf, Philipp Angerer, and Fabian J. Theis. SCANPY: large-scale single-cell gene expression data analysis. Genome Biology, 19(1):15, February 2018.

[23] Romain Bulteau and Mirko Francesconi. Real age prediction from the transcriptome with RAPToR. Nature Methods, 19(8):969–975, August 2022.

[24] Sayali Anil Alatkar and Daifeng Wang. ARTEMIS integrates autoencoders and Schrödinger Bridges to predict continuous dynamics of gene expression, cell population, and perturbation from time-series single-cell data.

[25] Seyednami Niyakan, Byung-Jun Yoon, Xiaoning Qian, and Xihaier Luo. Biologically Interpretable VAE with Supervision for Transcriptomics Data Under Ordinal Perturbations, March 2024. Pages: 2024.03.28.587231 Section: New Results.

[26] Lucas Seninge, Ioannis Anastopoulos, Hongxu Ding, and Joshua Stuart. VEGA is an interpretable generative model for inferring biological network activity in single-cell transcriptomics. Nature Communications, 12(1):5684, September 2021.

