## Supplementary Sections for "time-ordVAE: improved temporal ordering of cells from single-cell gene expression time course data"

### ordVAE supplement


January 2026

#### 1 Supplementary methods

##### 1.1 Time-ordVAE

The neural network architecture of the time-ordVAE is a standard VAE with a linear time prediction head. The encoder and decoder are multi-layer perceptrons with batch normalisation and ReLU activation functions. The encoder takes as input the gene expression data and outputs the mean and variance of the latent space. The decoder takes as input the latent space and outputs the reconstructed gene expression data. The linear time prediction head takes as input the latent space and outputs the predicted time. The loss function is a combination of the reconstruction loss, the KL divergence loss, and the ordinal regression loss. The model is trained using the Adam optimiser with a learning rate of 0.005. The hyperparameters of the model are: `n_latent = 50`, `hidden_layers = [256, 128, 64]`, `batch_size = 1024` (512 for Waddington-OT), `time_weight = 1`, `kl_weight = 0.00025 * n_latent`, `n_epochs = 100`, and `time_noise = 1.0`.

###### 1.1.1 Ordered probit

The ordered probit model arises from assuming a latent variable model with a zero mean Gaussian noise term,

$$t = \mathbf{wz} + \epsilon \ , \ \epsilon \sim \mathcal{N}(0, \sigma) \ . \tag{1}$$

The probability that the cell belongs to the ordinal level $y_k$ is linked to the latent variable (time) by the threshold $\theta_k$ as $P(Y < y_k) = P(t < \theta_k)$ . Therefore, the probability that $y$ has a given ordinal level given the latent embedding is

$$P(y = 0|\mathbf{z}) = P(\theta_0 < t^* + \epsilon \leq \theta_1|\mathbf{z}) = \Phi(\theta_1 - t^*) - \Phi(\theta_0 - t^*) \ , \tag{2}$$

where the $\theta$ values are the known edges of the time windows, $\Phi$ is the normal cumulative distribution function, and $y$ is the ordinal variable. The total likelihood is given by

$$\mathcal{L}_{ord}(\mathbf{w}|t_i^*, y_i) = \sum_{k=1}^{K} \mathbf{y}[k] log(\Phi(\theta_k - t_i^*) - \Phi(\theta_{k-1} - t_i^*)) \tag{3}$$

where $\mathbf{y}[k]$ is an indicator which is 1 if $y_i$ is class $k$ and otherwise is 0. In the case with overlapping windows instead of an indicator we map the overlapping windows to the disjoint ones

$$\mathcal{L}_{ord}(\mathbf{w}|t_i^*, y_i) = \sum_{k=1}^{K} \mathbf{Y}^*[y, k] log(\Phi(\theta_k - t_i^*) - \Phi(\theta_{k-1} - t_i^*)) \tag{4}$$

where $\mathbf{Y}^*$ is a matrix where each element gives the probability a disjoint window ($k$) contributes to an overlapping window ($y$).

##### 1.1.2 Cumulative logit

The cumulative logit model also has a latent variable interpretation, taking the same form as Equation 1 but assuming the noise term follows the logistic distribution. The model applies linear regression to the logit of the cumulative probability.

$$logit(P(y \leq j)) = \theta_j - t^* \ . \tag{5}$$

As before, $y$ is an ordinal variable; $j$ is an arbitrary level; $\theta_j$ is its associated threshold (in our application fixed by the sample time or window); and $t^*$ is the predicted latent time. The cumulative probability that $y$ is equal to or less than an ordinal level $j$ is

$$P(y \leq j|\mathbf{z}) = \frac{1}{1 + \exp(-(\theta_j + \mathbf{wz}))} = \phi(\theta_j - \mathbf{wz}) \ , \tag{6}$$

where $\phi$ is the sigmoid function. As before the probability can be derived from the cumulative probability function,

$$\begin{aligned} P(y = j|\mathbf{z}) &= P[y \leq j|\mathbf{z}] - P[y \leq j - 1|\mathbf{z}] \\ &= \phi(\theta_j - \mathbf{wz}) - \phi(\theta_{j-1} - \mathbf{wz}) \ . \end{aligned} \tag{7}$$

The likelihood is

$$\mathcal{L}_{cl}(\mathbf{w}|t_i^*, y_i) = \sum_{k=1}^{K} \mathbf{Y}^*[y, k](\phi(\theta_j - \mathbf{wz}) - \phi(\theta_{j-1} - \mathbf{wz})) \ . \tag{8}$$

As before $Y^*$ maps disjoint windows to overlapping ones; if the training labels are non-overlapping this can be an indicator variable as in Equation 3.

#### 1.2 Benchmarking methods

##### 1.2.1 Psupertime:

Psupertime is a supervised pseudotime inference method which uses ordinal regression to infer pseudotime from scRNA-seq data . The method uses a linear model to predict the ordinal labels from the gene expression data. We use the python implementation of the method pypsupertime available at `https://github.com/claassenlab/pyPsupertime`. The method was run with default parameters. We ran into memory issues when running the method on the full dataset. In order to apply the method to the larger datasets we subsampled the train data then made predictions on the whole dataset in batches.

##### 1.2.2 Sceptic:

Sceptic is a supervised pseudotime inference method which uses a support vector machine to infer pseudotime from scRNA-seq data . It decomposes ordinal regression problem into a series of binary classification tasks. We use the python implementation of the method available at `https://github.com/Noble-Lab/Sceptic`. Sceptic uses nested cross validation to select the best hyperparameters for each fold of the data. We used the inner loop to carry out the grid search but modified the outer loop depending on the evaluation *i.e.* all-train, k-fold or leave-one-out. The k-fold setting is the same as the published method. The method was run with default parameters.

##### 1.2.3 TemporalVAE:

TemporalVAE is a supervised pseudotime inference method which uses a variational autoencoder to infer pseudotime from scRNA-seq data . The method uses a deep neural network to predict the time from the VAE's latents. We use the python implementation of the method available at `https://github.com/StatBiomed/TemporalVAE` and `https://github.com/StatBiomed/TemporalVAE-reproducibility/`. The method was run with default parameters. We ran into memory issues when running the method on the full datasets due to the dataloader working on dense matrices. In order to apply the method to the larger datasets we subsampled the train data then made predictions on the whole dataset in batches.

##### 1.2.4 RaPTOR:

RaPTOR is a supervised pseudotime inference method which uses a pre-trained model to infer developmental time from gene expression using prebuilt organism specific models `https://github.com/LBMC/RAPToR`. It finds the developmental time which maximises the correlation between the query and reference gene expression profiles. It was developed for bulk data but can also be applied to single-cell data.

#### 1.3 Datasets

##### 1.3.1 Dyngen simulated data:

The dyngen simulated data (synthetic/dyngen/14.rds) was downloaded from Zenodo `((https://doi.org/10.5281/zenodo.1443566))` (doi: 10.5281/zenodo.1443566) and appears in the original benchmarking paper . The dataset contains 2412 cells and 932 genes and was generated using the dygen package . Time labels were generated based on the simulation time and models were trained on these labels using a k-fold cross-validation scheme.

##### 1.3.2 Waddington-OT:

We benchmarked the methods on the Waddington-OT dataset which was downloaded from GEO (Accession: GSE122662). After QC (see below), cells from GDF9 batches were excluded. In addition to the day labels the measured iPSC cells were given a day label of 19. Three ordinal time encodings were generated: windowed_day_exp1 (base adjacent-midpoint windows), windowed_day_exp2 (coarsened windows from merged adjacent base bins), and windowed_day_exp3 (overlapping windows, sampled from intervals containing each day). Test train splits were carried out in the following manner: leave-one-out (*i.e.* train on all times but one), in-distribution (*i.e.* randomly assign folds then perform k-fold cross-validation) and all-train (*i.e.* train on all the data).

##### 1.3.3 Mouse:

We benchmarked the methods on a mouse embryogenesis atlas . h5ad files were downloaded from `https://omg.gs.washington.edu/` and processed (see below). The post-natal time point was encoded as day 19.75 (max day +1). Windows were constructed as above. Test train splits were defined by labeling 19.75, 10, 13, 15, and 17 as test, followed by random assignment of 5% of remaining cells to test. 5,000 Seurat-v3 highly variable genes were selected (subset=True) for downstream analysis. Due to the size of this dataset all methods were trained once per evaluation on the dataset, leading to a less comprehensive evaluation of different training schemes. Additionally, all methods were trained only on highly variable genes.

##### 1.3.4 Drosophila:

We benchmarked the methods on a Drosophila embryogenesis dataset . The dataset was downloaded from GEO (Accession: GSE190149). Cells were filtered based on QC metrics (see below). Temporal windows were converted to ordinal intervals. For regression methods the window centre was used as the target variable. Due to the smaller number of time-points no coarsening was applied. As in the Waddington-OT dataset we used leave-one-out, in-distribution and all-train evaluation schemes.

##### 1.3.5 Bulk RNA-seq:

We downloaded accurately staged bulk RNA-seq dataset of Drosophila embryogenesis (S1 Table). To compare the bulk RNA-seq with the single-cell data we created pseudo-bulk from the single-cell data by grouping cells using the time intervals in Table 1 and the predicted time. We converted the pseudo-bulk and bulk RNA-seq to FPKM to facilitate comparison. We calculated the Spearman correlation across all genes between all time points.

### 2 Supplementary Figures

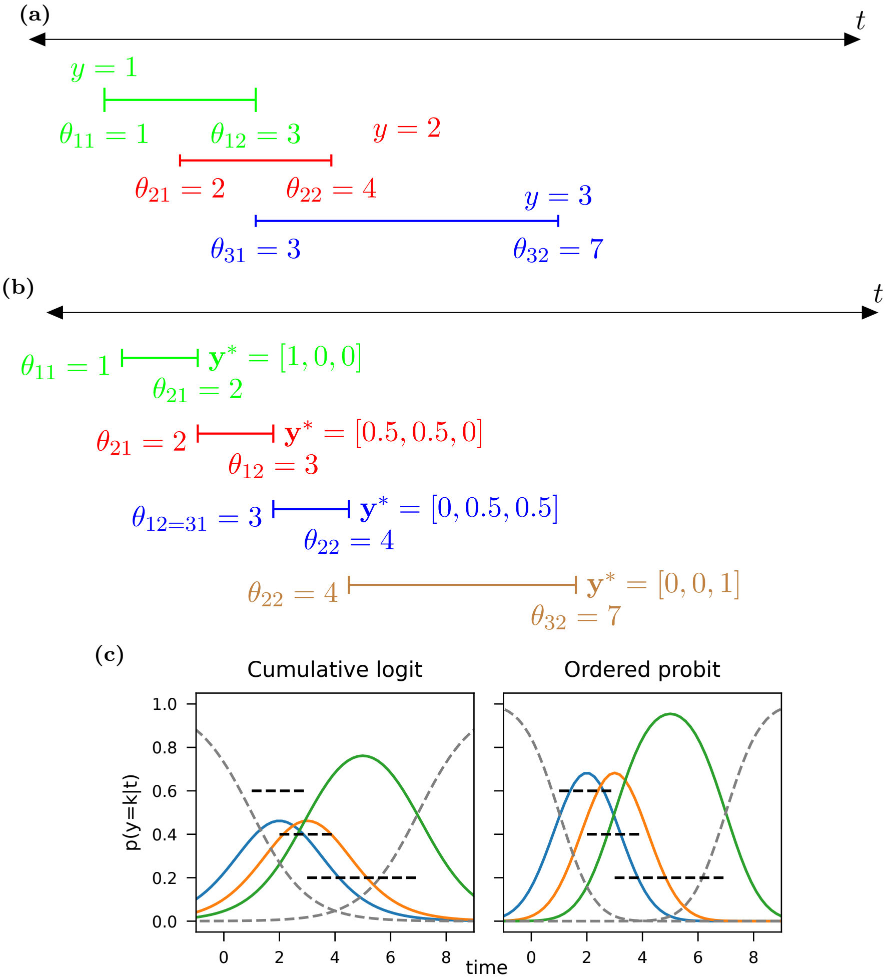


Figure 1: (a) Joint partition of t. Overlapping time windows cannot be used for edges in ordinal regression. (b) Joint partition of t, resolved into disjoint sections. Suitable for ordinal regression, mapping back to original windows with weights in $y*$. (c) Conditional probabilities for ordered probit and cumulative logit ordinal regression models for the overlapping edges in (a).

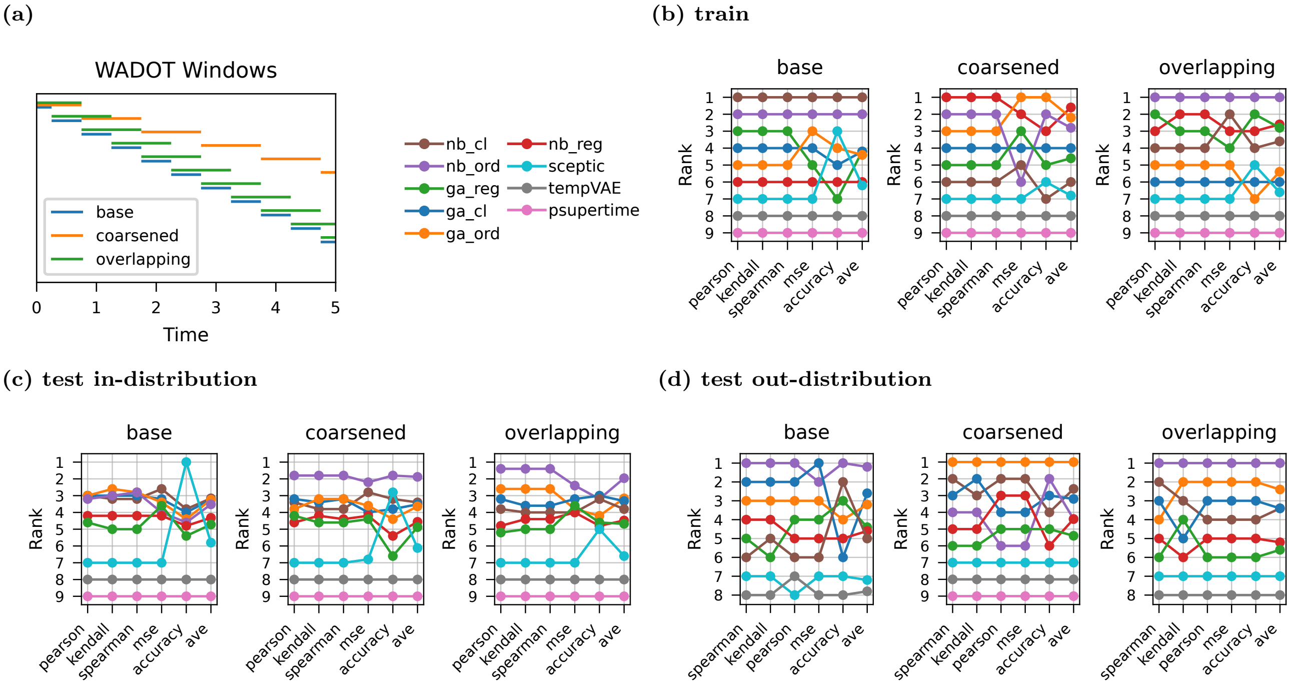


Figure 2: (b),(c), (d) Rank plot of the methods benchmarked using different training regimens: train, test in-distribution (k-fold) and out-of-distribution (leave-one-out). The training labels used for time are given by (a). Methods were evaluated against the ground truth time (base) in terms of on correlation (Pearson, Kendall and Spearman), distance (MSE) and class accuracy.

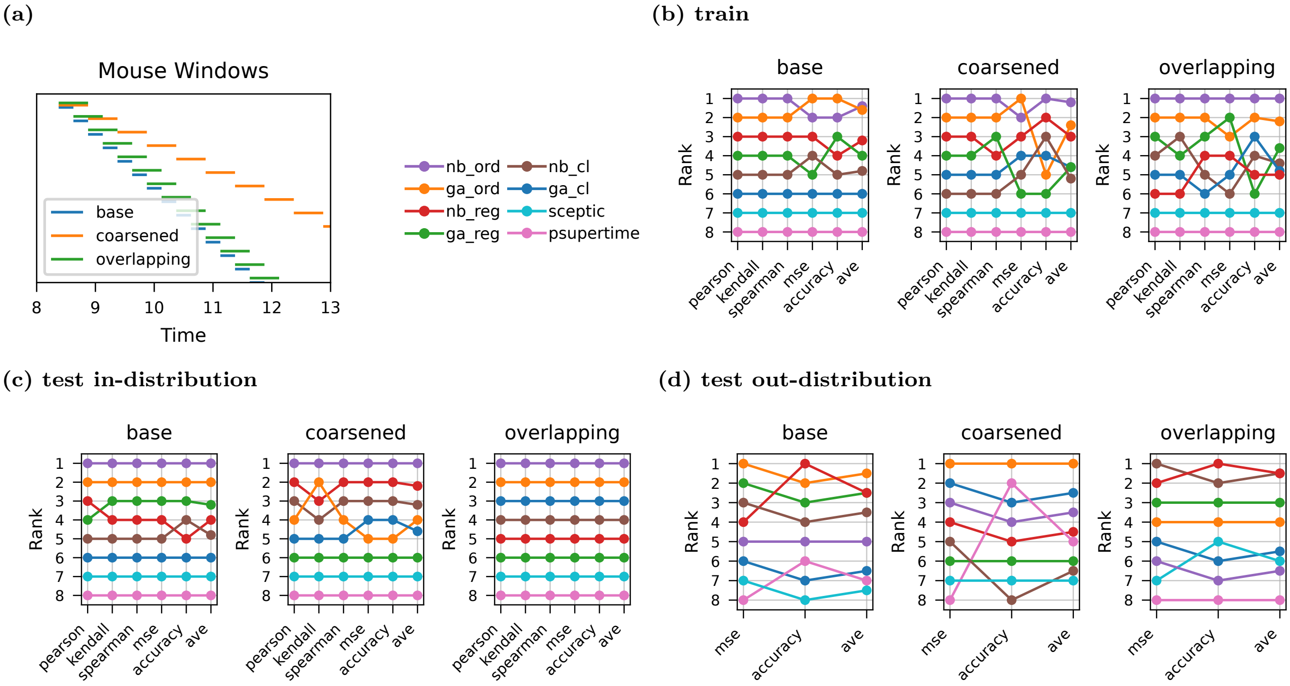


Figure 3: (b),(c), (d) Rank plot of the methods benchmarked using different training regimens: train, test in-distribution (k-fold) and out-of-distribution (leave-one-out). The training labels used for time are given by (a). Methods were evaluated against the ground truth time based on correlation (Pearson, Kendall and Spearman), distance (MSE) and class accuracy.

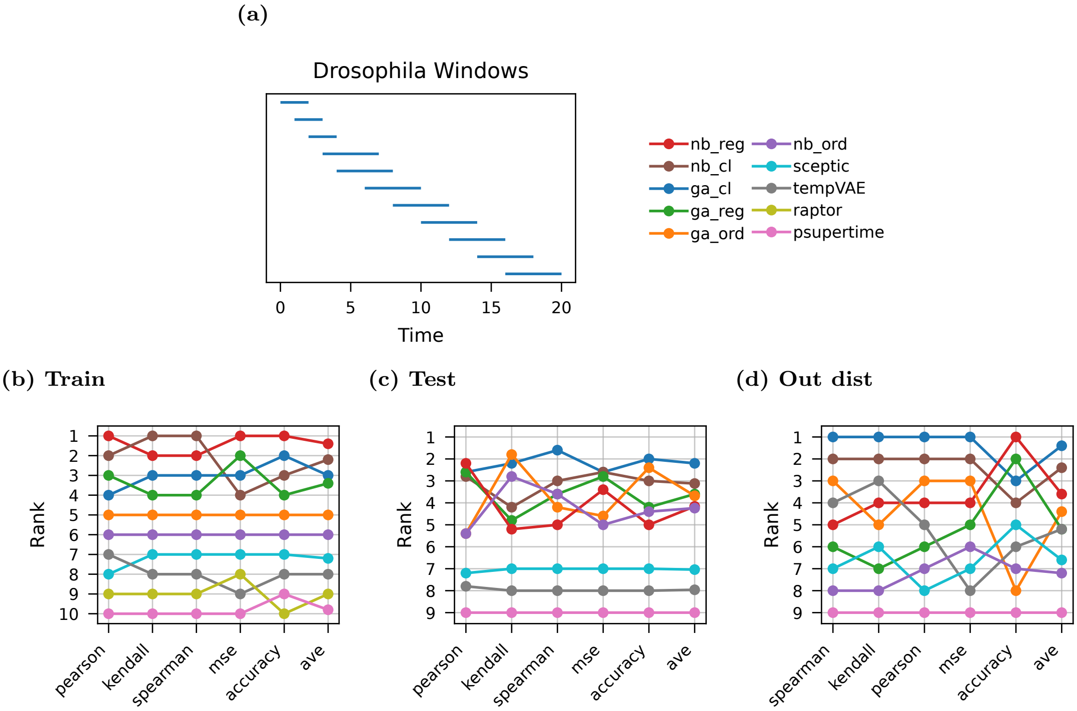


Figure 4: (b),(c), (d) Rank plot of the methods benchmarked using different training regimens: train, test in-distribution (k-fold) and out-of-distribution (leave-one-out). The training labels used for time are given by (a). Methods were evaluated against the ground truth time based on correlation (Pearson, Kendall and Spearman), distance (MSE) and class accuracy.

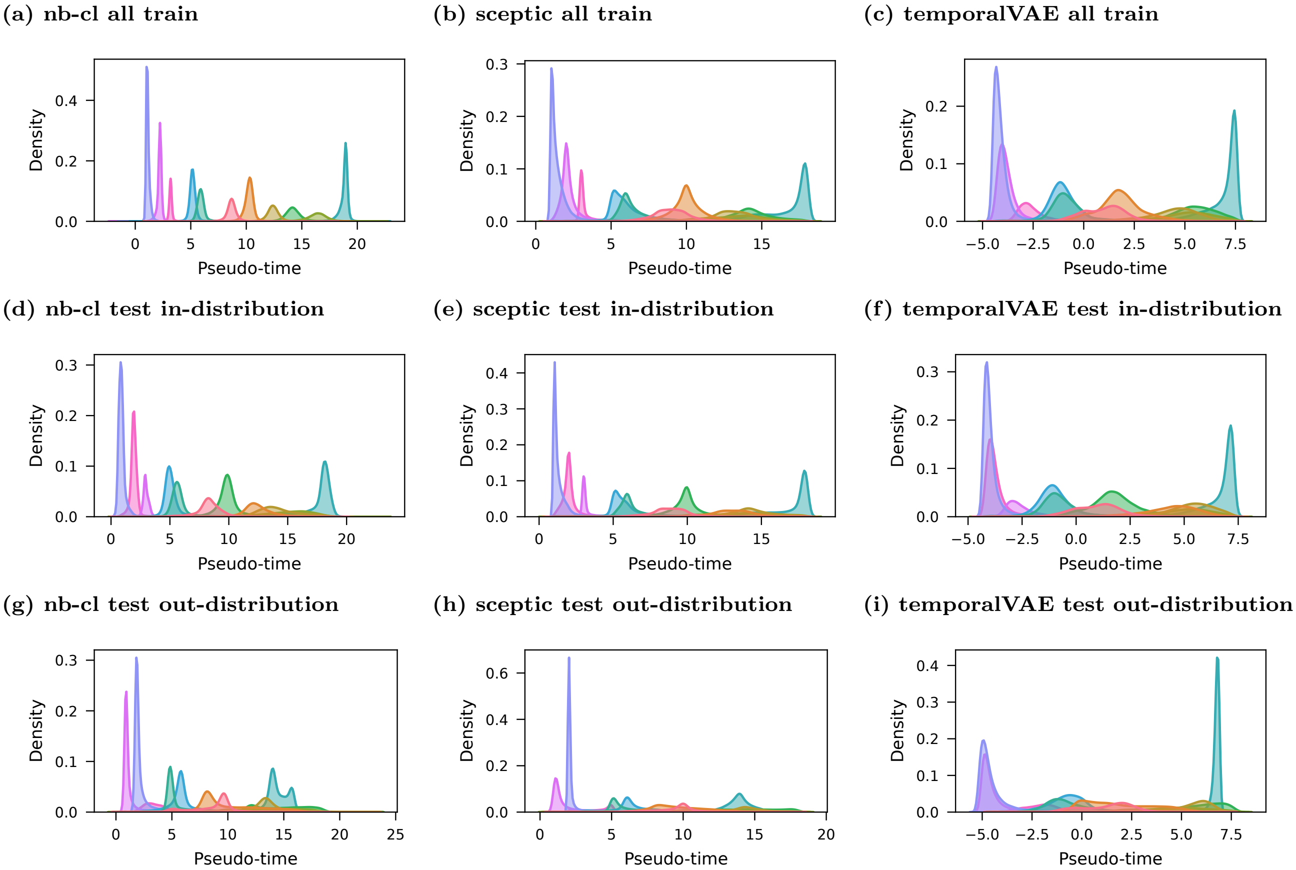


Figure 5: Distribution of pseudo-time predictions for the Drosophila dataset, for different training regimens and methods. The distributions are shown for the train, test in-distribution and test out-of-distribution sets.
